# Delayed onset but preserved rate of healing in irradiated skin: the strength of full-thickness incisions in pig skin after a single dose of X rays

**DOI:** 10.64898/2026.12.04.771504

**Authors:** Mark R. Baker

## Abstract

**Purpose:** Surgeons increasingly operate in tissue that has been irradiated. This study provides quantitative, mechanistic data to inform that practice: when to operate after radiotherapy, when to remove sutures, how long to support the wound and when to delay loading, and when to choose vascularised tissue transfer over primary closure.

**Model rationale:** We used a single dose of 18 Gy as a simplified, standardised model of radiation injury to skin. Expressed as a biologically effective dose or 2-Gy-equivalent dose (EQD2), such a dose can be placed alongside conventional, hypofractionated and stereotactic regimens, past and present, so the findings can be extrapolated across changing practice. We used the pig because porcine and human skin share the same architecture. Both are thick, relatively hairless and firmly attached (“fixed”) to the underlying tissues, with a well-developed dermis, rete ridges and a similar collagen composition, and both heal full-thickness wounds mainly by granulation and re-epithelialisation. Rodent skin is loose, carries a panniculus carnosus and heals largely by contraction. Wound strength was measured on dumbbell specimens with a parallel gauge section. This geometry loads the specimen uniformly and makes it fail across the wound in the gauge section, rather than tearing at the grip edges where stress concentrates.

**Methods:** In 24 female Large White pigs, one of two dorsal skin fields received 18 Gy of 250 kV X rays; the other served as an unirradiated control. Five weeks later, a 40 mm full-thickness incision was made in each field. Biopsies taken 1–10 weeks after incision were loaded to fracture in an Instron 1122 tensile tester, and healing was followed histologically.

**Results:** Wound strength followed a sigmoid time course in both groups. The healing rate (gain in fracture load) was preserved after irradiation: 18.7 N/week in control wounds and 20.6 N/week in irradiated wounds (not significantly different). Onset was delayed by about 2 weeks (regression intercepts 1.92 and 3.91 weeks), in step with delayed revascularisation. The irradiated wound therefore reached each strength milestone about 2 weeks later. At 10 weeks it had reached a plateau at about 60% of control strength (p < 0.01). Control wounds reached the fracture load of intact skin.

**Clinical implications:** In irradiated fields, the wound behaves as if it is about 2 weeks behind and has a lower ceiling of strength. This supports longer wound support, later suture removal and loading, and vascularised tissue transfer for high-risk closures. It also identifies endothelial recovery as a target for adjunct therapy. Clinical timing intervals should still be set by trial evidence.

## 1. Introduction

Radiotherapy is indicated for about half of all patients with cancer (Delaney et al., 2005), and global demand continues to grow (Atun et al., 2015; Borras et al., 2016). In England, 9% of cancers diagnosed in 2013–2016 were treated with surgery and radiotherapy, and a further 7% with surgery, radiotherapy and chemotherapy (Public Health England, 2020). Current practice places surgery in irradiated tissue at the centre of several pathways:

- **Breast reconstruction**. Post-mastectomy radiotherapy (PMRT) is now often given as one-week hypofractionated courses (Murray Brunt et al., 2020). It affects implant and autologous reconstruction differently (Jagsi et al., 2018; Heiman et al., 2021), and premastectomy radiotherapy with immediate reconstruction is being tested in randomised trials (Schaverien et al., 2024).
- **Rectal cancer**. Short-course radiotherapy followed by chemotherapy before total mesorectal excision has become an established option (Bahadoer et al., 2021).
- **Soft-tissue sarcoma**. Preoperative radiotherapy is preferred for many extremity sarcomas (Salerno et al., 2021), and hypofractionated preoperative schedules are being adopted (Guadagnolo & Baldini, 2024). Preoperative treatment doubles the rate of wound complications (O’Sullivan et al., 2002).

Adjuncts aimed at irradiated tissue, such as hyperbaric oxygen, remain supported only by low-certainty evidence (Lin et al., 2023). Incisional negative-pressure therapy reduces infection but not dehiscence in surgical wounds generally (Norman et al., 2022).

Delayed and impaired healing of irradiated wounds has been recognised for decades (Powers et al., 1967; Olivotto et al., 1989; Triedman et al., 1990), and it has been reviewed repeatedly since (Tibbs, 1997; Dormand et al., 2005; Wang et al., 2006; Haubner et al., 2012). Late radiation injury is now understood as a process in which several mechanisms interact: endothelial injury and loss, chronic oxidative stress, persistent TGF-β1 signalling, myofibroblast activation and cellular senescence (Martin et al., 2000; Stone et al., 2003; Bentzen, 2006; Yarnold & Brotons, 2010; Straub et al., 2015; Wang et al., 2016; Citrin et al., 2017; Venkatesulu et al., 2018). Quantitative data on how the gain in wound strength unfolds over time in irradiated skin come mostly from rodents (Gorodetsky et al., 1988, 1990; Bernstein et al., 1993). Rodent skin differs fundamentally from human skin (Wong et al., 2011; Zomer & Trentin, 2018; Davis et al., 2026).

Here we measure the mechanical strength of healing full-thickness incisions in previously irradiated pig skin, using sequential biopsies, tensile testing of gauge-section specimens and histology. The experiment was designed around the interaction between radiotherapy and surgery, and it uses a secondary surgical trauma to show when fibroplasia begins and how it progresses in irradiated dermis.

### 1.1 Rationale for the model

#### Dose

A single dose of 18 Gy was chosen as a simplified, standardised model of radiation injury to skin. Within the linear-quadratic framework, any schedule can be expressed as a biologically effective dose or EQD2 (Fowler, 1989; Bentzen et al., 2012). Using an α/β ratio of about 2.5–3 Gy for late dermal injury and for wound healing in skin (Gorodetsky et al., 1990), a single 18 Gy corresponds to an EQD2 of roughly 76–82 Gy (our calculation). This places it alongside high-dose conventional, hypofractionated and stereotactic courses. Whether the linear-quadratic model holds for large single doses is debated (Brenner, 2008; Kirkpatrick et al., 2008), so these equivalences are approximate. A single dose nevertheless removes the confounding effects of overall treatment time and fraction size, so the result is a well-defined biological insult that can be related to schedules as they change.

#### Species

Porcine and human skin are both thick, relatively hairless, and firmly attached (fixed) to the underlying fascia. Both have a relatively thick epidermis and dermis with well-defined rete ridges and similar collagen and lipid composition, and both heal full-thickness wounds mainly by granulation tissue formation and re-epithelialisation (Sullivan et al., 2001; Seaton et al., 2015; Summerfield et al., 2015; Davis et al., 2026). The dermis of fixed-skinned animals is supplied from segmental vessels through musculocutaneous perforators (Daniel & Williams, 1973), comparable to the perforator-based supply of human skin (Taylor & Palmer, 1987). In loose-skinned rodents, the skin is supplied largely by direct cutaneous vessels running with the panniculus carnosus, and wounds close mainly by contraction (Daniel & Williams, 1973; Wong et al., 2011; Zomer & Trentin, 2018; Davis et al., 2026).

#### Test geometry

Specimens were cut as dumbbells with a parallel gauge section. This is the standard tensile specimen for elastomers (ASTM D412, Method A), and it has been applied to excised human skin (Ní Annaidh et al., 2012). The geometry avoids stress concentration and tearing at the grip edges, loads the gauge section uniformly, and makes the wound fail within that section, which is where the wound lies. In soft fibrous tissue, dumbbells produce far more failures within the gauge section and far fewer grip failures than straight strips (Wale et al., 2021). Stress concentrations at grips or at abrupt changes in section lower the measured strength (Feng & Jasiuk, 2010).

## 2. Materials and methods

### 2.1 Animals

Twenty-four female Large White pigs (*Sus scrofa*) were admitted to the animal house at 10–12 weeks of age, when they weighed 20–25 kg. They were 15 weeks old at irradiation. Anaesthesia was induced as in the author’s preceding studies. On the basis of a preliminary study, a dorsal midline area was chosen for the wound studies.

### 2.2 Field placement

The posterior field was placed approximately 20 mm ahead of the anterior margin of the kidneys, and the anterior field 40 mm forward of it. After an acclimatisation period of 2 weeks, the skin at each site was shaved and cleaned with chlorhexidine in alcohol, and two 40 mm × 40 mm fields were marked by tattooing with Indian ink. One week after marking, one field on each animal was randomly allocated to irradiation; the other served as the unirradiated control.

### 2.3 Irradiation

Under anaesthesia, a 6 mm thick lead template with a 40 mm × 40 mm aperture was positioned over the field. The field received a single dose of 18 Gy of 250 kV X rays.

### 2.4 Wound production

Five weeks after irradiation, each dorsal skin field was shaved, rinsed with chlorhexidine in alcohol, and cleaned with a povidone-iodine surgical scrub (Betadine; NAPP Ltd.). A standard 40 mm full-thickness incision was made to the base of the dermis along the dorsal midline. The incision was cut with a Swann-Morton No. 20 blade held in a purpose-made holder, which kept the quality, straightness, angle and depth of the cut constant. Depth was set at 5 mm, and a new blade was used for each group of incisions. Blood was removed from the wound surface with sterile gauze. Each incision was closed under minimal tension with two interrupted polyester sutures (Ethiflex No. 4), leaving a suture-free region of at least 20 mm in the centre of the wound. The sutures were removed after a primary healing period of 5 days to reduce the risk of infection.

### 2.5 Biopsy and specimen preparation

Full-thickness biopsies were taken from the irradiated and control fields of each pig at 1, 2, 3, 4, 5, 6 and 10 weeks after incision; between 3 and 7 biopsies were used at each interval. Each biopsy measured 20 mm × 40 mm, was taken from the centre of the field, and had its long axis perpendicular to the wound. Fields in which the wound had reopened, or which showed radiation-induced necrosis or stitch necrosis, were excluded.

Each biopsy was pinned out to its initial *in vivo* dimensions, to preserve its intrinsic dimensions and pre-existing stresses, and then frozen to −40 °C. Fat and appendages were trimmed from the underside of the dermis to prevent slipping during testing. Specimens were cut from the frozen biopsies with a dumbbell-shaped cutter that had a parallel gauge section 22 mm long and 3 mm wide, with the wound axis centred across the gauge section. Testing was perpendicular to Langer’s lines.

### 2.6 Wound thickness

Wound thickness was measured on frozen, unfixed specimens, to avoid fixation artefact, using vernier callipers under a binocular microscope. The interface between granulation tissue and dermis could usually be located by probing the edge of the specimen with a blunt seeker, which revealed the difference in texture between the two regions. Specimens were equilibrated in normal saline at room temperature for at least 30 min before testing.

### 2.7 Tensile testing

Specimens were mounted between two spring-loaded, serrated grips that maintained a constant gripping force as the specimen thinned during elongation. A Perspex back-plate set the initial grip separation at exactly 30 mm and ensured reproducible alignment; it was removed immediately before each test. The specimen holder carried a constant-environment cell through which 0.15 M saline at 37 °C was circulated. The holder was mounted on a universal testing instrument (Instron Model 1122), with the upper grip attached through a load cell (Instron type 2611-317) to a crosshead moving at a constant 20 mm min^−1^. Extension continued until the specimen fractured and the load returned to zero. The load-cell output was digitised by a microcomputer (Acorn/BBC Model B), which recorded the maximum load sustained before fracture; any subsequent fall in load was taken to indicate fracture or yield. Ultimate tensile strength was estimated as fracture load divided by the cross-sectional area of the wound, wherever the wound thickness could be measured.

### 2.8 Histology

Wounds in control and irradiated fields were examined histologically with a modification of Mallory’s stain for collagen and with periodic acid–Schiff (PAS) reagent. Sampling constraints prevented a quantitative assessment of revascularisation, so angiogenesis was followed qualitatively.

### 2.9 Statistics

Groups were compared with *t*-tests. The healing rate was estimated by linear regression of fracture load on time over the linear phase of recovery. The delay in onset was estimated from the intercepts of the regression lines with the time axis.

## 3. Results

### 3.1 Histology

Histologically, one week after incision the epidermis had closed over all uninfected wounds, so wounds in both irradiated and unirradiated skin appeared to have healed normally.

- **Control wounds at 1 week** were filled extensively with amorphous collagenous material, which stained lightly with aniline blue and contained a dispersion of non-collagenous protein. Sinusoidal blood vessels with a PAS-positive basement membrane lining were present.
- **Irradiated wounds at 1 week** were poorly vascularised, and large quantities of non-collagenous protein were deposited unevenly in the lesion.
- **Infection**. Polymorphs were sparse in all wounds, indicating no secondary infection.
- **Control wounds at 3 weeks:** immature collagen fibres had bridged the lesion and vascular density had returned to normal.
- **Irradiated wounds at 3 weeks** were by then highly vascularised. The granulation tissue around the vessels was richer in collagen, with less non-collagenous material than before.
- **Both groups at 10 weeks:** collagen organisation appeared to have returned to normal, new collagen fibres bridged the wounds, and the original site of the lesion was no longer readily discernible.

### 3.2 Wound strength

Figure 1 shows the load required to fracture wounds in irradiated and unirradiated skin as a function of time after incision, with the fracture load of intact skin from age-matched animals for comparison. In both groups, strength followed a distinct sigmoid time course (Figures 1 and 2).

**Figure 1.**
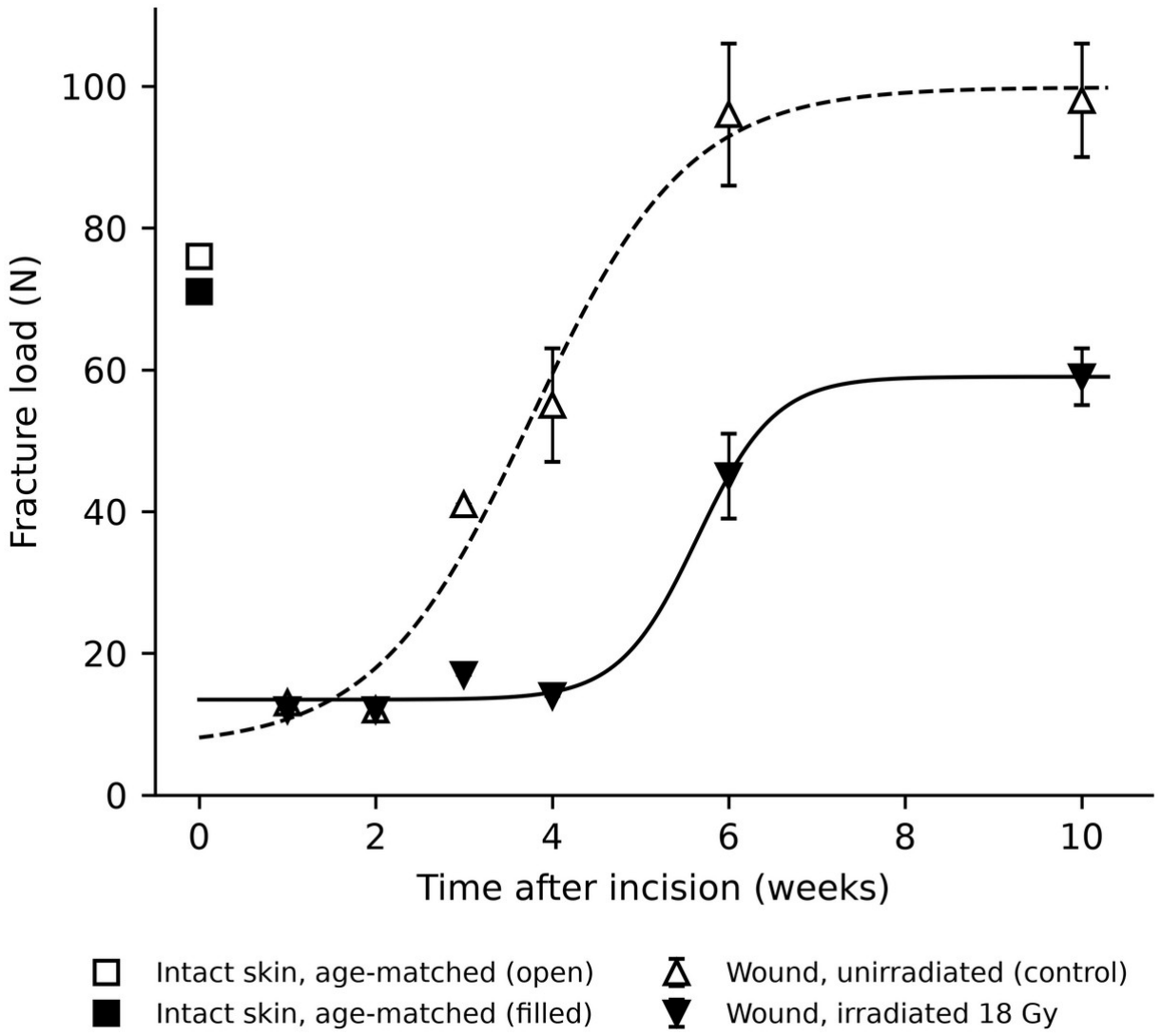
Fracture load of full-thickness dermal incisions versus time after incision in pig skin irradiated with a single dose of 18 Gy of 250 kV X rays (filled triangles) and in unirradiated skin (open triangles). Squares: intact, unwounded skin from age-matched animals. Measurements were made perpendicular to Langer’s lines; pigs were 15 weeks old at irradiation; each point represents approximately four pigs; error bars ± SE where legible. Curves are logistic fits. Values were digitised from the original printed figure.

**Figure 2.**
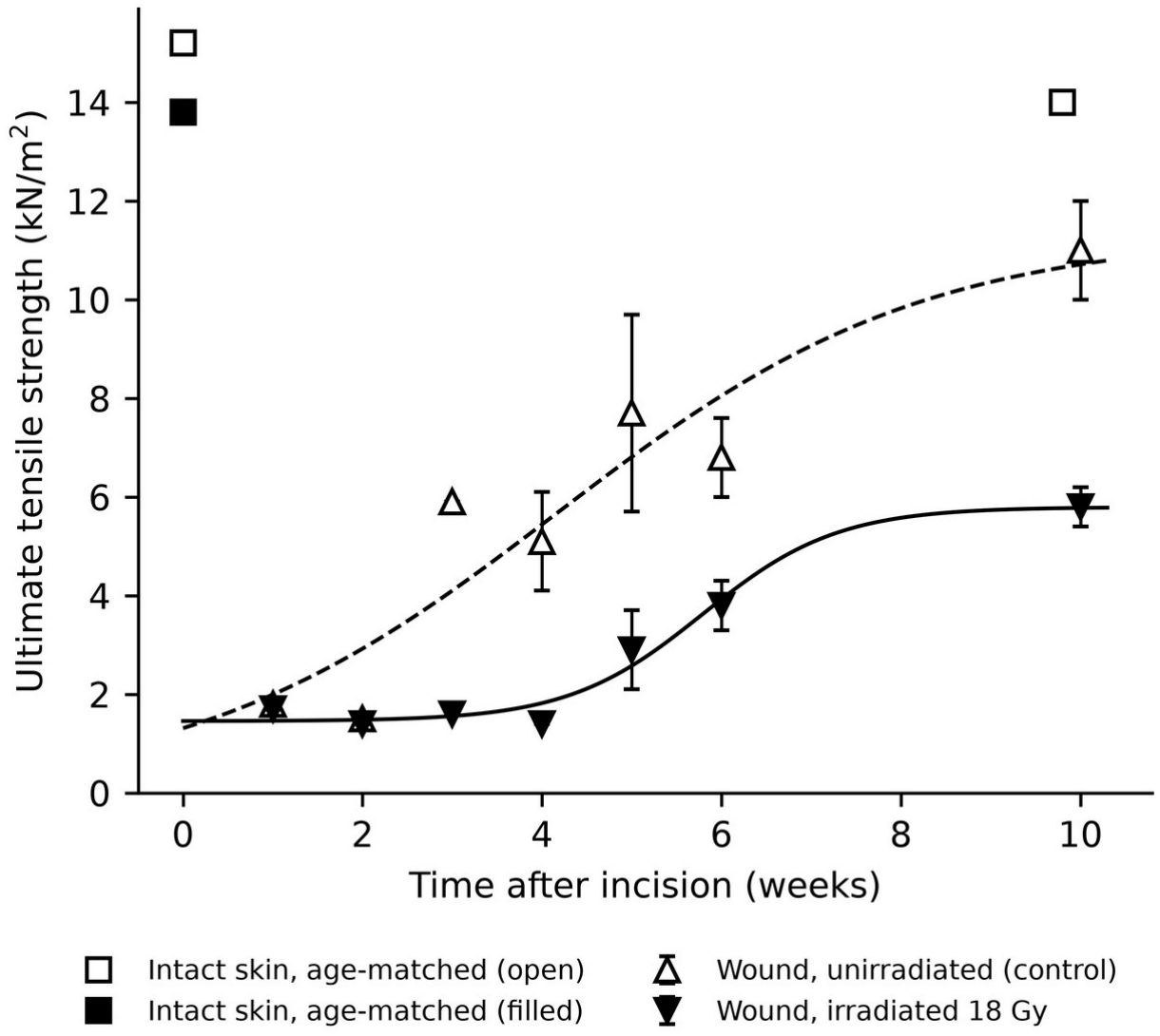
Nominal ultimate tensile strength of the same wounds versus time; symbols as in Figure 1. Values were digitised from the original printed figure.

#### Lag phase

At first the wounds gained no significant strength (*t*-test, p > 0.1), remaining at about 15% of the strength of intact skin. During the first 2 weeks, fracture load did not differ between irradiated and control wounds (p > 0.05). In both groups, rapid gain in strength began about 1 week after vascular ingrowth became visible histologically (Section 3.1).

#### Healing rate

Once recovery began, the healing rate was not impaired by irradiation. Control wounds gained strength at 18.668 N/week between 2 and 6 weeks (r = 0.975, p < 0.001); irradiated wounds gained 20.58 N/week between 4 and 6 weeks (r = 0.88, p < 0.001). The two rates did not differ significantly (p > 0.1).

#### Delayed onset

In irradiated skin, revascularisation and the subsequent recovery of strength were both delayed. The regression lines crossed the time axis at 1.92 weeks for control wounds and 3.91 weeks for irradiated wounds, a delay of 1.99 weeks between two nearly parallel lines. The first significant increase in strength (p < 0.05) was seen at 3 weeks in control wounds and at 5 weeks in irradiated wounds.

#### Final strength

At 10 weeks, control wounds had reached a fracture load approximately equal to that of intact skin from animals of the same age. Irradiated wounds were significantly weaker (p < 0.01), with a fracture load of about 60% of control. Nominal ultimate tensile strength showed the same pattern (Figure 2). At 10 weeks, control wounds had a strength of about 11 kN/m^2^ against about 14–15 kN/m^2^ for intact skin, and irradiated wounds about 5.8 kN/m^2^.

## 4. Discussion

### 4.1 Clinical context and current evidence

Wound complications in irradiated fields remain common, and the latest evidence comes from several areas of surgery.

#### Extremity sarcoma

In the randomised Canadian trial, wound complications occurred in 35% of patients after preoperative radiotherapy and in 17% after postoperative radiotherapy (O’Sullivan et al., 2002). Preoperative radiotherapy is nevertheless favoured for many extremity sarcomas, partly because late fibrosis tended to be less frequent than after postoperative treatment (31.5% vs 48.2%, p = 0.07; Davis et al., 2005; Salerno et al., 2021). A specialist series still recorded 32% major wound complications after preoperative radiotherapy, with surgery 4–8 weeks after radiotherapy (Tseng et al., 2006).

#### Free flaps and timing of radiotherapy

Microvascular free flaps tolerate neoadjuvant irradiation well, with fewer late recipient-site complications than adjuvant irradiation (Chao et al., 2012).

#### Breast reconstruction

With PMRT, complications at 2 years were 38.9% after implant reconstruction and 25.6% after autologous reconstruction (Jagsi et al., 2018). PMRT applied to implants carries 17.6% reconstructive failure and 37.5% severe capsular contracture (Ricci et al., 2017). Autologous flaps fare similarly whether irradiated before or after reconstruction (Kelley et al., 2014; Heiman et al., 2021), and the sequence is being re-examined in trials of premastectomy radiotherapy (Schaverien et al., 2024).

#### Perineal wounds

After abdominoperineal resection, preoperative radiotherapy doubled perineal wound complications (47% vs 23%) (Bullard et al., 2005). Myocutaneous flap closure roughly halves the odds of perineal complications compared with primary closure (Devulapalli et al., 2016).

#### Head and neck

In salvage laryngectomy, pharyngocutaneous fistula occurs in 27.6% of patients, against 14.3% after primary laryngectomy, and onlay vascularised flaps reduce it to 10.3% (Sayles & Grant, 2014).

#### Spine

Before decompression for metastatic cord compression, prior spinal radiotherapy was associated with major wound complications in 32% of patients versus 12% without it (Ghogawala et al., 2001).

#### Rectal cancer: interval to surgery

The interval between radiotherapy and surgery is set by trials designed mainly around oncological endpoints:

- In Lyon R90-01, waiting 6–8 weeks rather than up to 2 weeks improved downstaging without increasing morbidity (Francois et al., 1999).
- In GRECCAR-6, waiting 11 rather than 7 weeks increased morbidity (44.5% vs 32%) and worsened mesorectal quality (Lefevre et al., 2016).
- Comparing 8 and 12 weeks, Terzi et al. (2020) found no significant difference in morbidity.

#### Adjuncts

Hyperbaric oxygen may reduce dehiscence after head and neck soft-tissue surgery (low-certainty evidence; Lin et al., 2023), but it did not prevent osteoradionecrosis in the HOPON trial (Shaw et al., 2019). Pentoxifylline with tocopherol regresses established superficial radiation fibrosis (Delanian et al., 2003; Lefaix et al., 1999). Fat grafting improves irradiated skin in clinical series and animal models (Rigotti et al., 2007; Sultan et al., 2011). Small-bite closure and prophylactic mesh reduce incisional hernia after laparotomy (Deerenberg et al., 2015; Jairam et al., 2017), although they have not been tested specifically in irradiated abdomens.

### 4.2 What this study adds for surgical practice

The central finding is clinically simple. Irradiation did not slow the healing rate: once repair began, irradiated wounds gained strength as fast as controls (about 19–21 N/week). Irradiation delayed the onset of repair by about 2 weeks and lowered the final level of strength. An irradiated wound therefore reaches each strength milestone about 2 weeks later than an unirradiated wound, and at 10 weeks it had reached a plateau at about 60% of control strength. Mouse skin shows a similar persistent deficit: after 18 Gy, wound strength was one-third to one-half of control for 3 months (Gorodetsky et al., 1988). This deficit fits the roughly twofold excess of wound complications seen clinically in irradiated fields. Four practical implications follow. They are offered as mechanistic support for current practice and, where noted, as hypotheses.

1. **Suture removal, wound support and loading**. Current advice to avoid strenuous activity for 4–6 weeks rests on the gain in strength of normal wounds (Ireton et al., 2013). On the present data, the equivalent milestones in irradiated tissue fall about 2 weeks later. That supports leaving sutures or staples in longer, prolonging external support, and delaying return to full load. No trial has tested this directly.
2. **Choice of closure**. Under tension, a lower ceiling of strength argues for reinforced closure. The link between onset and revascularisation argues for importing unirradiated, well-vascularised tissue: flaps for perineal, pharyngeal and sarcoma defects, and autologous rather than implant reconstruction after PMRT. Clinical outcomes are consistent with this (Sayles & Grant, 2014; Devulapalli et al., 2016; Jagsi et al., 2018).
3. **Adjuncts**. If endothelial recovery limits the onset of repair, pro-angiogenic or vascular-protective adjuncts are logical targets. The current evidence for hyperbaric oxygen, fat grafting and pentoxifylline–tocopherol is modest and mostly indirect (Section 4.1).
4. **Timing**. The kinetics of endothelial injury suggest that tissue biology favours an early window after irradiation (Section 4.3). GRECCAR-6 is consistent with this, as morbidity was higher after a longer wait (Lefevre et al., 2016), but other trials are not. Intervals are therefore best set by oncological evidence.

#### Why control wounds reached the fracture load of intact skin

Classic rodent data show a sigmoid gain in strength, with most of the gain by about 6 weeks and a plateau at about 80% of unwounded skin (Levenson et al., 1965, as summarised by Ireton et al., 2013). Unirradiated mouse wounds reached about 80% at 150 days (Gorodetsky et al., 1988).

The most likely reason for the higher end-point here is the test geometry. The dumbbell gauge section makes the specimen fail across the wound, not by edge tearing at the grips. Dumbbells give more valid failures within the gauge section and higher measured strengths than strip specimens (Wale et al., 2021; Feng & Jasiuk, 2010), and different specimen types do not give identical results (ASTM D412). Strength ratios derived from strip tests, such as those on 2-mm mouse segments (Gorodetsky et al., 1988), are therefore not directly comparable.

The second reason is the model. In fixed, human-like porcine skin, wounds repair by matrix deposition rather than contraction (Sullivan et al., 2001; Davis et al., 2026). In loose-skinned rodents, contraction driven by the panniculus carnosus dominates (Zomer & Trentin, 2018).

A thicker scar may also contribute. On a stress basis, control wounds at 10 weeks remained below intact skin (about 11 vs 14–15 kN/m^2^ in Figure 2, roughly 75–80%).

### 4.3 Mechanism: vascular regeneration as the rate-limiting step for onset

Fibroplasia, and with it the gain in wound strength, depends on viable fibroblasts in the wound. The initial delay before revascularisation can be abolished by injecting fibroblasts directly into the wound (Krueger et al., 1978).

If repair depended only on the proliferative capacity of fibroblasts present in the field at irradiation, those cells would carry latent or degenerative damage from the primary dose. The rate of collagen synthesis, and hence the healing rate, would then fall throughout repair. That was not observed. The healing rate was unchanged, and only the onset was delayed, by an interval that matched the histologically observed delay in vascular regeneration. The observations are therefore consistent with a vascular regeneration model of wound healing. On this view, the new connective tissue of the reticular dermis comes mainly from perivascular cells of the loose connective tissue that arrive with the regenerating vessels, rather than from resident dermal fibroblasts. The rate-limiting factor would then be fibroblast migration into the lesion, not fibroblast proliferation.

In pig skin, vascular function changes in two waves after irradiation, with a marked slowing of blood flow that peaks about 12 weeks after irradiation (Moustafa & Hopewell, 1979). A secondary trauma brings this latent vascular impairment forward. Irradiated endothelial cells show impaired wound repair (Klein-Soyer et al., 1990). Clinically, the vascular damage has often been attributed to obliterative endarteritis (Miller & Rudolph, 1990). The swine data point to endothelial cell loss instead. After single doses of about 16–26 Gy, the dermal endothelial population stays at control levels while the epidermal basal layer is depleted (nadir about 23–24 days after irradiation). Loss of endothelial cells in the papillary plexus then underlies a second phase of breakdown between about 36 and 70 days (Archambeau et al., 1984, 1985). Our incisions were made 5 weeks after irradiation, at the start of this endothelial phase. Loss of a single endothelial cell interrupts the continuity of a capillary, and a non-confluent capillary is not subsequently repaired by proliferation (Stearner & Christian, 1971). These kinetics suggest that, biologically, surgery after a large single dose is best performed early, before endothelial loss develops, so that viable fibroblasts can migrate into the wound. Current molecular data add endothelial apoptosis, senescence and TGF-β1-driven fibrosis to this picture (Paris et al., 2001; Martin et al., 2000; Wang et al., 2016; Venkatesulu et al., 2018). These processes interact with the dermal fibroblast population, which itself declines from about 14 weeks after irradiation (Hamlet & Hopewell, 1988).

Even when histology suggests that organisation is complete, the fracture load of irradiated wounds never reaches that of control wounds. By then, vascular function in unwounded irradiated dermis has largely recovered (Moustafa & Hopewell, 1979). The wounds, however, were made while dermal vascularity and blood flow were still declining. As a result, less collagen relative to non-collagenous material was deposited in the granulation tissue, a difference visible with Mallory’s stain. This accounts for the lower final strength.

#### Residual injury

A latent parenchymal lesion would make the response to a secondary trauma independent of the interval between irradiation and surgery. A vascular lesion would make the response greatest soon after irradiation, before vascular regeneration is complete. Simmonds et al. (1989) re-irradiated pig skin 17–52 weeks after a primary dose. The ED50 values for dermal necrosis did not differ from those of previously unirradiated skin, indicating little effective residual injury, which runs contrary to the latent-damage hypothesis. Residual injury has been described in mouse skin months after irradiation (Denekamp, 1975). In pig skin, the findings may reflect reduced radiosensitivity of previously irradiated skin as a consequence of vascular injury from the first dose (Simmonds et al., 1989).

#### Fixed versus loose skin

The kinetics of wound healing differ between fixed- and loose-skinned animals. In the mouse, fracture load rises in an apparently biphasic way. Irradiation depresses the healing rate throughout, with no clear delay in onset (Gorodetsky et al., 1988). In fixed-skinned animals, the dermis is supplied from segmental arteries through perforators. In loose-skinned animals, the perforators supply only the adjacent muscle, and the dermis is supplied by direct cutaneous arteries running with the panniculus carnosus (Daniel & Williams, 1973). This difference in vascular supply may mitigate the influence of angiogenesis in rodent wounds. It may also explain the different kinetics. Measurements also differ: wound fracture tests in loose-skinned animals involve disrupting the panniculus carnosus (Gorodetsky et al., 1988). Such tests are not directly comparable with those in fixed-skinned animals.

#### Stress versus load

Many wounds lacked a clear interface between granulation tissue and the underlying tissue before fixation, so unfixed thickness could not be measured in every specimen. The ultimate tensile strength is therefore a nominal value. It assumes that the wound is mechanically homogeneous and that the cross-section does not narrow during testing, although Poisson contraction reduces the area at fracture. For this reason we based our conclusions on fracture load.

### 4.4 Limitations

The model used a single dose of orthovoltage X rays and a single interval (5 weeks) between irradiation and surgery. The pigs were young and still growing. The EQD2 framing relates the dose to clinical schedules only approximately (Brenner, 2008; Kirkpatrick et al., 2008). The clinical implications are mechanistic inferences that should be tested in clinical studies.

## 5. Conclusions

After a single dose of 18 Gy, incisional wounds in fixed, human-like pig skin healed at a normal rate. Healing began about 2 weeks late, in step with delayed revascularisation, and the wounds reached a plateau at about 60% of control strength. These findings support the view that late radiation damage to skin is primarily vascular (Hopewell, 1990). A dermal incision, acting as a secondary trauma, reveals the impairment during healing. It does so well before the normal late effects appear: the decline in dermal fibroblast density from about 14 weeks (Hamlet & Hopewell, 1988) and atrophy at 16–26 weeks. Clinically, the irradiated wound runs about 2 weeks behind and has a lower ceiling of strength. This supports prolonged wound support, delayed loading, and vascularised reconstruction in irradiated fields.

## Acknowledgements

The author thanks the late Dr George W. Cherry (Department of Dermatology, University of Oxford; co-founder of the European Pressure Ulcer Advisory Panel), supervisor of the DPhil, and Professor Terence J. Ryan (Department of Dermatology, University of Oxford), examiner.

